# seqMAE: a sequence-based multiomics autoencoder reveals cellular transcription factor binding landscapes

**DOI:** 10.64898/2026.11.29.769941

**Authors:** Fangxin Cai, Yuanhua Huang

## Abstract

Single-cell multi-omics (scMultiomics) technologies with paired transcriptome and chromatin accessibility bring great promise to identify the master regulators of cellular differentiation or disease occurrence. However, existing methods for inferring cellular activity landscapes of transcription factors (TF) are hindered by the high data sparsity and incompleteness of annotated sequence motifs. Here, we introduce seqMAE, a DNA sequence-based deep learning method that utilizes TF’s RNAs and chromatin accessibility in scMultiomics to decode the binding of hundreds of TFs in each cell and each region. After achieving accurate reconstruction, we derived multiple TF-predictive features and demonstrated that the inferred TF activities can effectively represent cellular states in multiple scMultiomics datasets. With bulk ChIP-seq data, we further validated the high prediction performance of our sequence model in identifying TF bindings across genomic regions, demonstrating its ability to capture TF binding patterns. Overall, our model may contribute to regulatory analysis for broad biological systems.

## 1 Introduction

Understanding the interaction between transcription factors (TFs) and chromatin is a key step in constructing gene regulatory networks (GRNs), which can subsequently contribute to inferring cell differentiation [1], dissecting disease progression, and making effective gene therapies [2]. Therefore, it has been a major focus in biomedical research, along with the development of both biotechnology and computational methods, including the following exemplified breakthroughs. First, chromatin immunoprecipitation sequencing (ChIP-seq) utilized high-throughput sequencing for TF binding profiling, especially via the ENCODE project [3]. However, given the large number of TFs, comprehensive ChIP-seqs are usually unfeasible for all TF-tissue combinations, not to mention the lack of high-quality antibodies for some TFs. Second, computational methods have also been developed to infer TF binding profiles purely from genomic sequences. Early deep learning methods, such as DanQ [4] and DeepSEA [5], take DNA sequences as inputs and leverage convolutional neural networks (CNNs) and recurrent neural networks (RNNs) to extract motif patterns. Cell-type specificity, however, is not prioritized as the DNA sequence alone is mostly identical across cell types in the same individual. Third, computational methods have been further extended to incorporate experimental data, allowing for consideration of cell-specific chromatin states. The ENCODE-DREAM challenge proposed training DNase-seq data in some cell types and extrapolating to others [6], given that the DNase-seq tracks in the inputs provide cell-type specificity. Later, other epigenomic tracks, assay for transposase-accessible chromatin using sequencing (ATAC-seq) and pseudobulk single-cell ATAC-seq (scATAC-seq) data, are shown to be effective in similar models [7].

Single-cell multiomics technologies, simultaneously profiling ATAC and RNA modalities [8, 9], can further facilitate context-specific GRN inference. The transcriptome provides an extra layer of cell-specificity in addition to the epigenomics, including information on the relation between TFs’ expressions and bindings. However, in the multiomics context, TF binding is often examined as an intermediate step for GRN inference rather than the focus itself. A common start of the GRN inference is to obtain a list of cis-regulatory elements (CREs), either simply from promoter and enhancer databases, or derived from context-specific scATAC data, or even aggregating co-accessible CRE pairs [10]. Then, candidate TF-CRE linkage is often solely determined by scanning the annotated TFs’ motifs in the query list of CREs, including CellOracle, SCENIC+, and others [11, 12, 13, 14, 15]. This initial TF-CRE may be further pruned when fitting the entire GRN model, and the TF-CRE linkages determined this way may be complicated by downstream CRE-target gene (TG) relations. While the DNA sequence defines the physical prerequisite for binding events, co-variation between TF expression and CRE accessibility may further improve the TF-CRE prediction [16] and is incorporated in some methods, including LINGER and FigR [17, 18].

However, multiple limitations exist in current TF-CRE inference strategies from scMultiOmics data. First, the correlation between TF’s RNA and CRE’s ATAC is challenged by the low expression levels, data sparsity, and technical noise. Second, motif scanning, on the other hand, may miss low-affinity binding sites. Non-specific TF binding is widespread, and many ChIP-seq peaks do not have corresponding motifs [19]. On the other hand, deep learning sequence models hold promise to (partially) address low-affinity binding, as the large number of parameters can accommodate flexible and fragmented signals, and incorporation of bulk RNA-seq data is also shown to outperform solely sequence-based approaches [19]. To our knowledge, single-cell multiomics GRN inference methods thus far do not explicitly model RNA expression with the DNA sequence as inputs, but rather use them in a stepwise manner, making it difficult to assess their interaction. In this work, we introduce seqMAE (a sequence-based multi-omics auto-encoder) that takes two-arm inputs, including the DNA sequences of CREs for predicting the prerequisites of TF binding and the TF’s RNA expression for facilitating the TF’s overall activities. Specifically, this framework enjoys the same spirit as scBasset [20] that extracts CREs’ sequence features via a CNN framework for projecting scATAC-seq data. Here, we further model the cellular embedding parameters by encoding from TFs’ RNA expression, so as to further derive features to explain TF’s bindings. Once the model is trained on a certain scMultOmics dataset, metrics corresponding to motif matching and correlation are extracted to predict cell-type-specific TF binding with pan-cell ChIP-seq data as a reference.

## 2 Results

### 2.1 seqMAE’s core model achieves accurate reconstructions of RNA/ATAC and effective representation of peaks/cells

The seqMAE’s core model aims to learn effective embeddings for each cell and each peak, consequently predicting the ATAC modality. Specifically, the model comprises two components: a CNN that takes in DNA sequences under scATAC peaks, and an autoencoder that takes in a TF expression matrix (Fig.1A; details in Methods). Briefly, each DNA sequence is reduced to a d-dimensional vector (d=32 by default; hereafter referred to as “sequence vectors”) via the convolution layers, and each cell is reduced to a vector of the same dimension (“cell vectors”) via the autoencoder. The product of cell and sequence vectors reconstructs the binary cell-by-peak scATAC-seq data via a sigmoid transformation. The model training is divided into 3 steps. First, a CNN model is trained using only scATAC data (details in Methods). Then, we train the autoencoder while fixing the CNN parameters. Finally, all parameters are fine-tuned.

**Figure 1:**
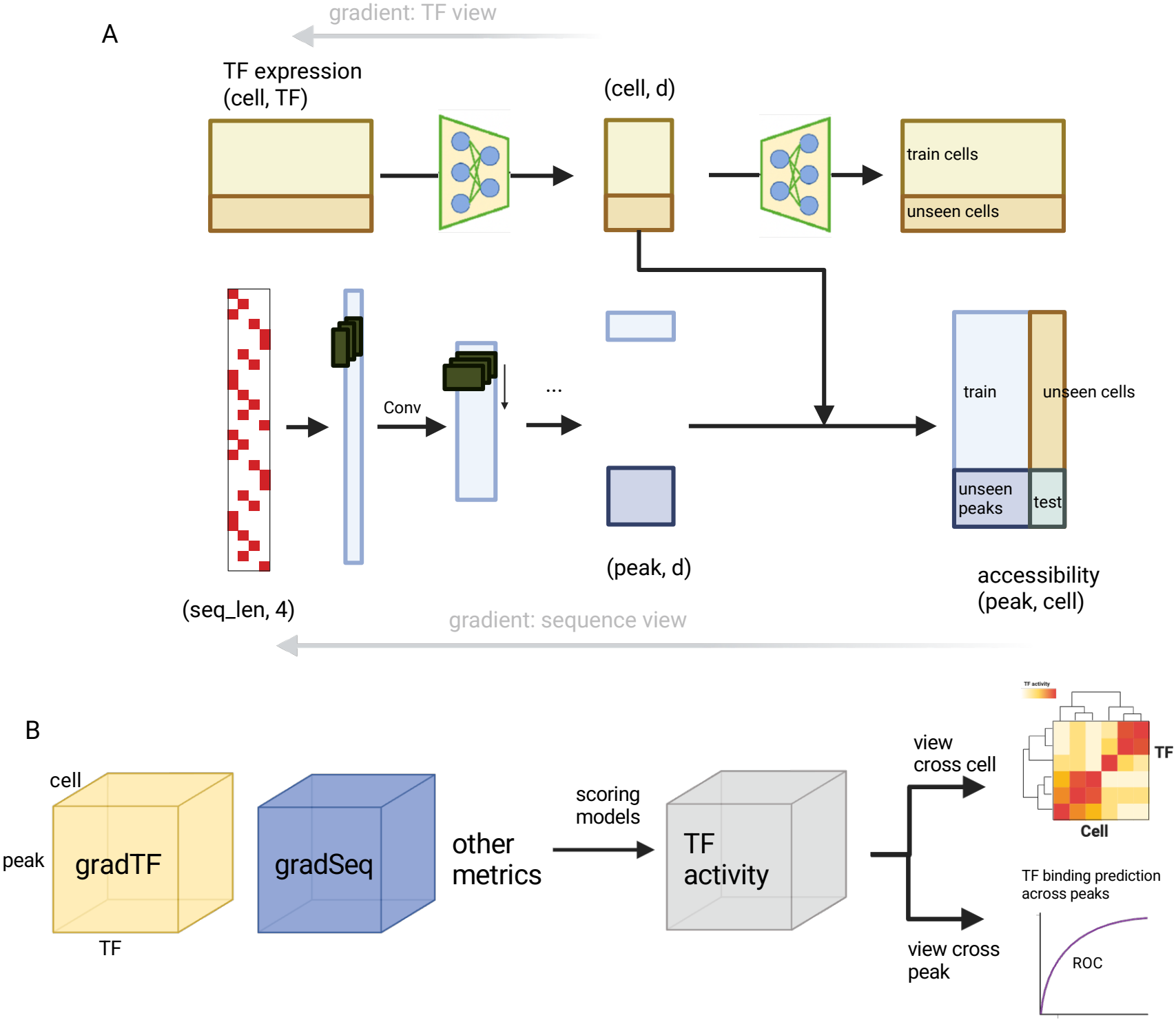
Overview of seqMAE model and its goal in cellular TF activity prediction. **(A)** Model architecture includes CNN layers to learn peak embeddings from the DNA sequences and cell embeddings from TF expressed RNA levels, consequently predicting the ATAC modality. **(B)** Schematics for downstream analysis. Gradient-based metrics with respect to TF expression and sequence inputs are extracted and used to estimate TF activity or binding.

We tested 3 different weight ratios of the ATAC and RNA modality in the loss function (Methods, Equation 6), 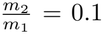, 1, and 10. Across features, a higher weight in the RNA modality improves RNA prediction and impairs ATAC prediction (Pearson correlation coefficient PCC = 0.386, 0.404, 0.407 for RNA, area under the receiver operating curve, AUROC = 0.825, 0.824, 0.821 for ATAC, in the order of increasing 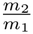). Across cells, 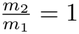 slightly outperforms 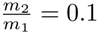 in ATAC modality (AUROC = 0.673, 0.675, 0.672 in the order of increasing 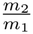). As our analysis mainly focuses on the ATAC modality, 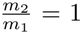 is used for downstream analysis.

We randomly hold out sequences and cells; therefore, the cell-by-peak matrix is divided into 4 blocks of varying visibility (Fig.1A). The scATAC test set is completely unseen in both modalities and is the most difficult to predict. To ensure that this core model is well designed and effectively trained, we performed a sanity check for its prediction on test blocks. When applying to a peripheral blood mononuclear cells (PBMC) dataset, we found our seqMAE model performed well. Specifically, the predicted TF expression achieves an average PCC of 0.4 per cell (across genes) and 0.39 per gene (across cells) (Table 1) . In the ATAC modality (Table 2), the model generalizes well across unseen sequences in the test set (AUROC per cell = 0.82), while the predicted variability across cells is moderate (AUROC per peak = 0.67). This performance is on par with what scBasset reported as well as our pretrained CNN (AUROC per peak = 0.68), indicating TF expression (as the cell encoder) is sufficient to explain accessibility variance across cells in unseen peaks.

**Table 1:** Sanity check of the performance in reconstructing and predicting the RNA modality.

|  |  | train | test |
|---|---|---|---|
| PBMC | pcc per cell | 0.437298 | 0.403641 |
|  | pcc per gene | 0.430587 | 0.390016 |
| HSPC | pcc per cell | 0.378874 | 0.345497 |
|  | pcc per gene | 0.380377 | 0.341403 |
| mouse brain E18 | pcc per cell | 0.630524 | 0.582802 |
|  | pcc per gene | 0.662000 | 0.600462 |

**Table 2:**
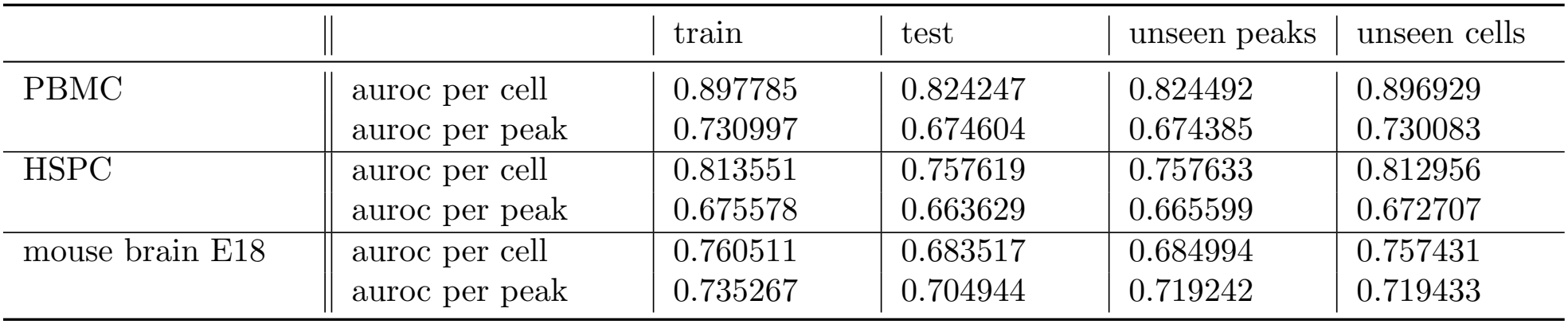
Sanity check of the performance in reconstructing and predicting the ATAC modality.

Next, we look for biologically meaningful patterns in latent cell and sequence vectors. Visualizing the cell vectors with UMAP reveals the distinction between cell types (Fig.2A). While some cell types, for instance, naive CD4 T cells and naive CD8 T cells, are not well separated, this is an expected result from the low number of TFs expressed. Visualizing the sequence factors similarly with UMAP reveals that sequences with the same motifs show weak localization (Fig.2B, first row). This is also as expected, since the presence of a motif does not always imply it is in use. On the same embedding, differentially accessible (DA) peaks show strong localization (Fig.2B, second row), indicating that the model prioritizes cell context, rather than the native sequence itself.

**Figure 2:**
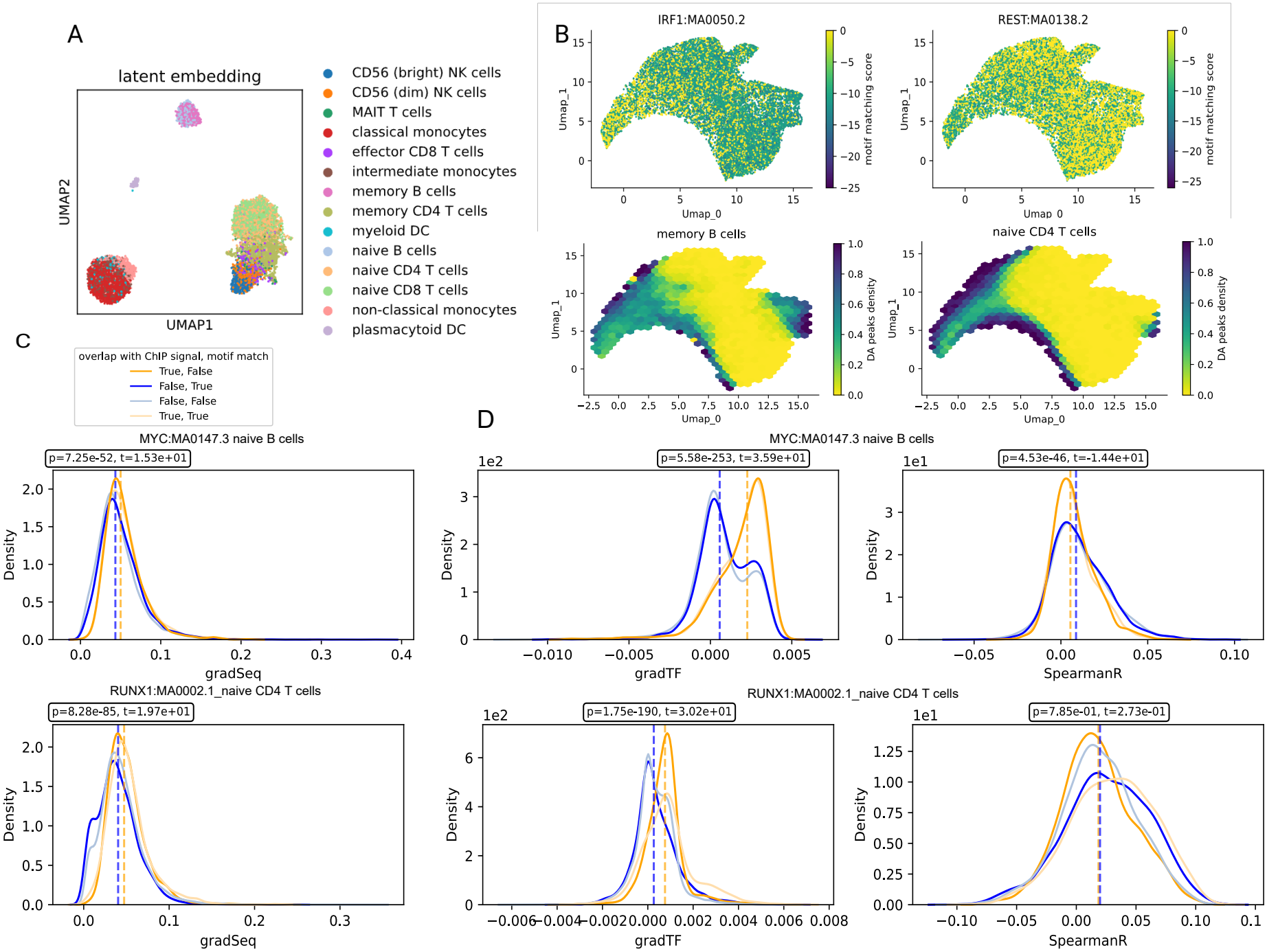
seqMAE learns biologically meaningful patterns in sequences and cells. **(A)** Umap embedding of 32-dimensional cell vectors. **(B)** Peak localization in the sequence vector embedding. First row: distribution of motif matching scores (log(FIMO p value), negative value indicates the presence of motif) visualized on the UMAP embedding of 32-dimensional sequence vectors. Peaks are randomly downsampled to 15% of total peaks for visualization. Second row: DA (differentially accessible) peaks visualized on the same embedding. **(C)-(D)** Distribution of baseline and gradient-based metrics in TF binding events. Peaks are categorized by overlap with ChIP signal and the presence of motif. SpearmanR: Spearman correlation coefficient between TF expression and peak accessibility. GradTF, gradSeq: gradient-based metrics from seqMAE (Methods). t-value and p-values (two-sided t-test) are calculated between ChIP-positive and negative peaks (2 orange lines combined vs 2 blue lines combined, median marked by vertical lines).

Of note, our primary goal is not to learn the most multifaceted embeddings for cells and peaks but to leverage this effective representation to decode the landscapes of TF binding activities. Therefore, we do not aim to outperform the state-of-the-art methods on multi-omics representation learning, but to achieve a comparable performance in a modular and interpretable framework.

### 2.2 seqMAE’s TF model derives gradient-based metrics to predict TF bindings

In order to infer the landscapes of TF bindings, we derive and extract gradient-based metrics with respect to (w.r.t.) sequence and TF expression inputs, corresponding to motif enrichment and correlation-based analysis. Fixing sequences, the gradient w.r.t. TFs (“gradTF”) is a peak-by-cell-by-TF tensor that indicates how sensitively peaks’ accessibility responds to TF expression. Fixing TF expression, gradient w.r.t. each sequence (“*gs*_*seq*_”), a tensor of (peak, cell, peak length, 4) dimension gives the attribution score at the base pair level. This value is commonly used to interpret CNNs in downstream motif enrichment analysis [21]. To transform *gs*_*seq*_ to motif-level information, we perform 1-D convolution along *gs*_*seq*_ *\*s*_*seq*_ with motifs’ position weight matrices (PWMs). The maximum absolute value (“gradSeq”) is a (peak, cell, motif)-dimensional tensor. This step is similar to motif matching, but in low-affinity or incomplete motifs, gradSeq still highlights sites of high attribution scores. Here, we show the gradSeq scores on 2 examples, RUNX1 binding in naive CD4 T cells and MYC in naive B cells (Fig.2C). The ground truth of the TF binding events is determined by overlapping scATAC peaks with ChIPseq peaks (for the same cell type and TF). Remarkably, we found that the gradSeq scores are significantly higher in ChIPseq-positive peaks than ChIPseq-negative peaks (p-value*<*1e-4), indicating that gradSeq is a strong proxy of TF binding. However, the conventional motif-matched (p-value*<*e-9 by FIMO [22]) and non-matched peaks gave small differences in gradSeq (light blue vs blue; light orange vs orange). Such results not only demonstrated that the gradSeq is powerful in correlating with the genuine TF binding (as probed by ChIPseq), but also suggested the discrepancy and limitation of the conventional motif matching strategy.

As gradTF is conceptually similar to correlation-based analysis, we compare it to the Spearman correlation coefficient (SpearmanR) between TF expression and denoised accessibility (Fig.2D). While SpearmanR shows a weak, sometimes reversed, relation between TF expression and binding, gradTF is consistently better separated in ChIP-positive peaks, indicating it is representative of binding. We attribute its performance to the autoencoder denoising TF expression while maintaining the cell-level variability that explains the peak accessibility difference.

### 2.3 Predicting TF binding and its cellular variability with gradient-based metrics

To predict cell-specific TF binding (TF activity) (Fig.1B), we first multiplied gradTF, gradSeq, and normalized predicted accessibility (details in methods), resulting in a cell-by-peak matrix for each motif. We investigated cell-level variability by averaging over peaks. In the example of ETS1, TF activity correlates well with its expression (Fig.3A). Such correlation analyses were further extended to the top 20 most highly variable TFs, returning PCC ranging from 0.09 to 0.82 (Fig.3B, right bars). This moderate to high correlation is expected as TF’s RNAs cannot always present their protein abundance and their binding activities. Furthermore, we used the inferred cellular-level activities of these 20 TFs to cluster cells, and we found these variable TFs broadly separate T cells, B cells, and monocytes (Fig.3B), further confirming the reliability of our inferred TF activities.

**Figure 3:**
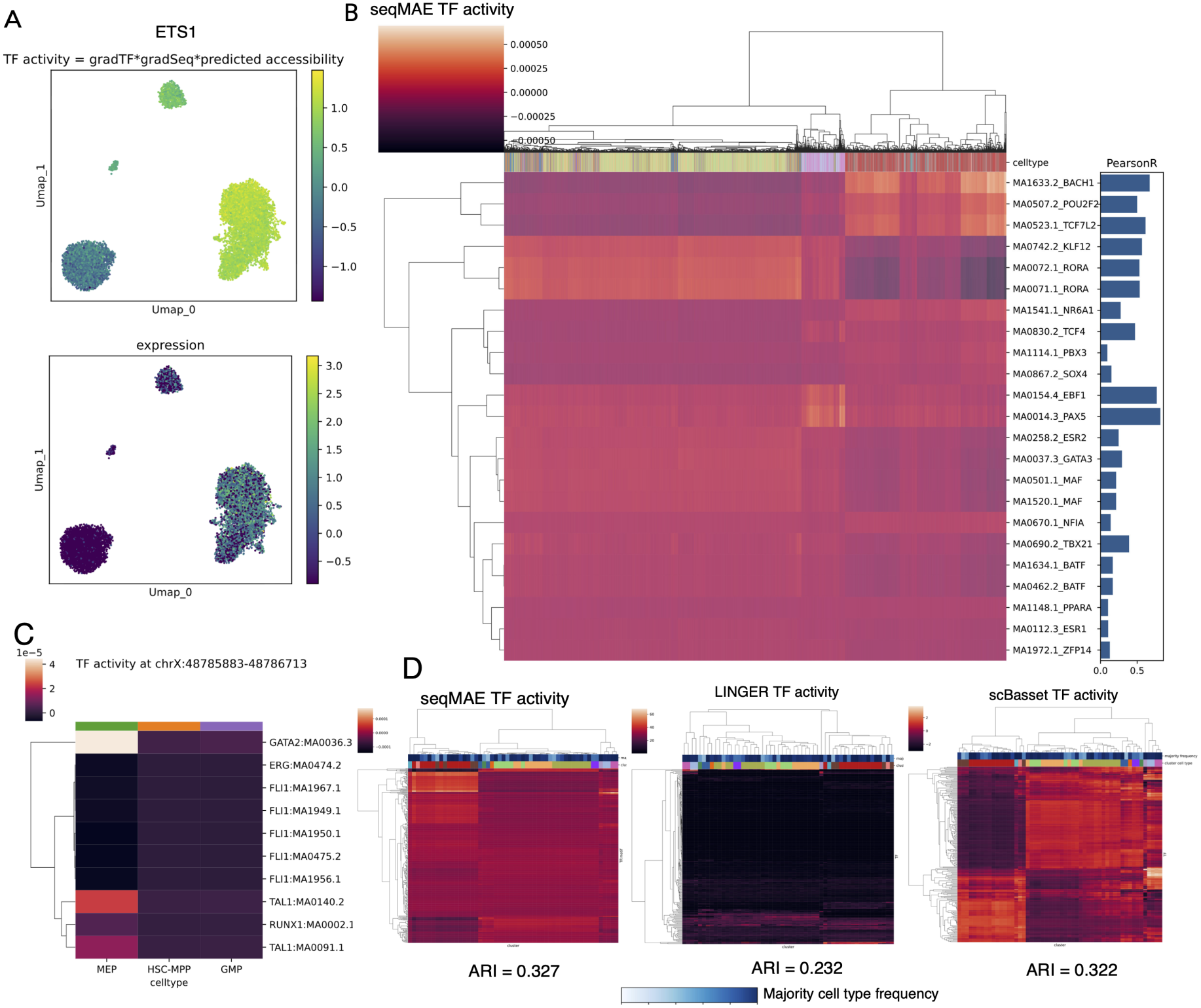
Cell-level TF activity estimated with the product of gradient-based metrics captures cell variability. **(A)** TF activity and expression of ETS1. **(B)** TF activity of the top 20 highest variable TFs that are expressed in *>*10% cells, and their correlation with expression. The color scheme of cell types is the same as Fig. 2A. **(C)** TF activity at the GATA1 promoter region in the HSPC dataset. **(D)** Activity of all expressing TFs in 54 Leiden clusters. As the 3 methods have different calculation strategies, the number of rows is different in the 3 heatmaps. ARI: adjusted rand index comparing cell type and hierarchical clusters (over the 54 Leiden clusters). Ground truth cell type for each Leiden cluster is assigned by majority vote.

Next, we performed the same analysis in a human hematopoietic stem cell (HSPC) dataset [23] that encompasses hematopoietic stem cells (HSCs), multipotent progenitors (MPPs), granulocyte-macrophage progenitors (GMPs), and megakaryocyte-erythroid progenitors (MEPs), and we found a similar result (**Supplementary Fig.1**A-B). As an example, we show the activity of 5 TFs (GATA2, FLI1, ERG, RUNX1, TAL1) at the promoter region of GATA1, lineage-specific gene [24]. In HSC, MPP, and GMP, none of these 5 TFs bind to the promoter. As cells move towards the MEP branch, GATA2, RUNX1, and TAL1 develop strong binding, and ERG, FLI1 to a lesser extent [24] (**Supplementary Fig.1**D). This trend is reflected in gradient-based TF activity, with GATA2 being the highest in MEPs, and ERG and FLI1 the lowest (Fig.3C). To examine the cell variability in a more complete set of TFs, we computed TF activity for all expressing TFs in 54 Leiden clusters. Hierarchical clustering of TF activity over the Leiden clusters shows better cell type separation, especially for memory CD4 T cells, compared to LINGER, [17], a multiomics GRN inference method that requires external bulk ATAC-seq and RNA-seq data. seqMAE’s TF activity clusters are comparable to scBasset in-silico mutagenesis in terms of concordance with cell type labels, but scBasset clusters appear to capture more detailed variability across cell types and TFs (Fig.3D).

### 2.4 Assessing TF binding and its genomic variability with cell type-specific bulk ChIP-seq data

Having established cellular variability of the gradient-based metrics, we next seek to find an accurate binding prediction across genomic sequences. To estimate the probability of binding for each peak, we fit a logistic regression with various metrics where the ground truth is obtained by ChIP-seq in matching cell types (Fig.4A). An ATAC peak is labeled positive if it intersects with any ChIP peak, and negative otherwise. As a complete ChIP-seq profile is rarely attainable, we randomly partition the peaks into 10 parts, using 10% to create a sparse ground truth for training and 90% for testing each time.

**Figure 4:**
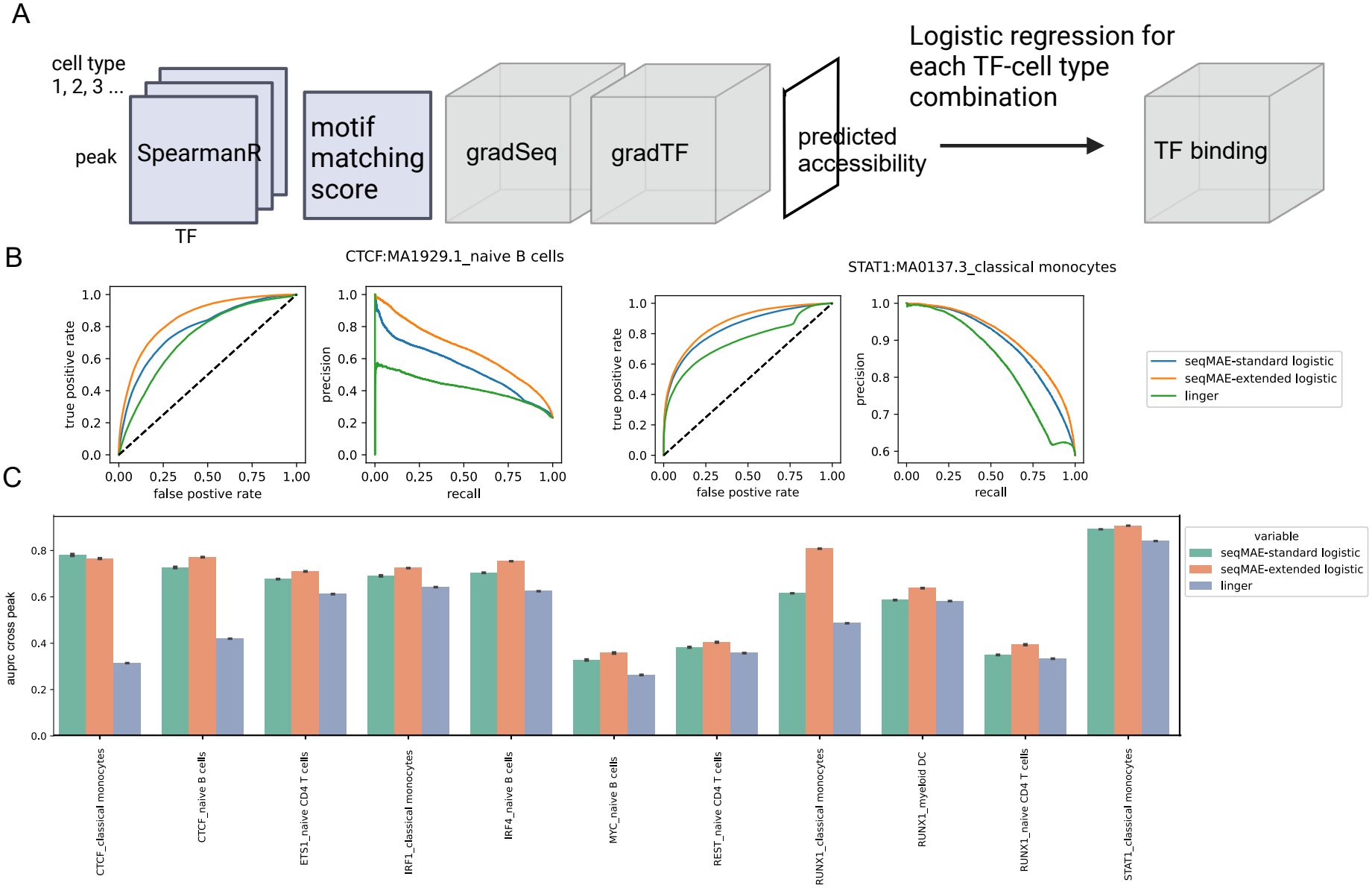
TF binding prediction evaluated across peaks. **(A)** Schematics of seqMAE-standard logistic regression. **(B)** seqMAE-standard and seqMAE-extended predicting TF binding in 2 example TF-cell type combinations. The regressions are fitted on 10% peaks. **(C)** AUPRC across peaks for seqMAE-standard and seqMAE-extended logistic regressions in 10-fold cross-validation. Same setting as above.

First, the product of gradSeq, gradTF, and normalized accessibility in the previous section is tested. This metric does not perform well across genomic sequences (**Supplementary Fig.2**B, D). We consider 6 metrics in total–two conventional metrics, SpearmanR between accessibility and gene expression, log(FIMO p-value) for motif matching; two gradient-based metrics from the model, gradSeq and gradTF; predicted accessibility; and the 32-dimensional sequence vectors. A 5-metric logistic regression is first tested, using SpearmanR, log(FIMO p-value), gradSeq, gradTF, and predicted accessibility. This is referred to as “seqMAE-standard”. Comparing with LINGER, seqMAE-standard predicts more accurately across peaks (Fig.4B-C). In particular, LINGER struggles with CTCF, showing low precision even at low recall thresholds. Besides the cross-peak evaluation (by column) for each condition (TF-cell type combination), we also performed cross-condition assessment (by row, i.e., across 11 TF-cell type combinations) for each peak and found the prediction across conditions is similar (**Supplementary Fig.1**E). The same pattern is observed in the HSPC dataset (**Supplementary Fig.1**C).

At the sequence level, both motif matching score and gradSeq may obscure more subtle signals. Both rely on database position weight matrices, and gradSeq, obtained from convolution, may be biased towards a few base pairs with extreme attribution scores. Exploring metrics of higher sequence resolution, we further added the sequence vectors to the logistic regression. This extended model (“seqMAE-extended”) encompasses 37 features, adding the 32-dimensional sequence vectors to the 5-dimensional standard model.

Fitted on 10% ground truth, we observe a better result for the extended mode (Fig.4C, **Supplementary Fig.1**C, E) in both datasets. Evaluating the combination of all 6 metrics (**Supplementary Fig.3**A-B), motif matching score, sequence vectors, and predicted accessibility contribute most significantly.

In application, ChIP-seqs on arbitrary TFs and cell types are rarely available, even for 10% of peaks. We then sought to fit logistic regressions with ChIP data from different reference cell types. This task is more challenging than the sparse ground truth, as the binding profiles would systematically differ from those in the target cell types. We compiled 2389 ChIP-seq experiments from ENCODE [3, 25, 26], encompassing 872 TFs and 177 cell types. These ChIP data are further grouped into pan-cell binding data, where, for a given TF, a peak is assigned a positive label if binding occurs in any cell type. MaxATAC [7] uses a similar approach, where TF binding site (TFBS) prediction is extrapolated to unseen cell types. Instead of training a deep CNN for each TF as in maxATAC, which is computationally expensive, seqMAE fits logistic regressions with only a few interpretable features. On pan-cell ChIP-seq references, seqMAE-standard exhibits a drop in performance but is still comparable to LINGER across peaks in most cases. However, for each peak across conditions (i.e., 11 TF-cell type combinations as listed in Fig.4C) in the PBMC dataset, seqMAE-standard performs worse (**Supplementary Fig.2**A-D), while seqMAE-extended becomes more unstable and is not always better than the standard mode. This is likely due to the higher number of variables in sequence vectors being more sensitive to systemic noise, especially with such extremely small test samples (i.e., 11 TF-cell type combinations). Overall, on pan-cell reference, seqMAE-standard is robust to biased TF binding data across peaks but struggles with cell type variability.

In pan-cell logistic regressions, the result depends on various factors of the reference ChIP data, such as the tissue measured, the number of datasets, etc., which vary from TF to TF. A reference closer to the ground truth is expected to perform better. Similarity between the reference and ground truth is measured with Jaccard distance [7]. Using the averaged ChIP signal in the pan-cell reference as a baseline, Jaccard distance indeed correlates negatively with area under the precision-recall curve (AUPRC) values (Pearson R = -0.78; **Supplementary Fig.3**C). The dependency diminishes in seqMAE-standard, further supporting that the logistic regressions are robust to biased references. When the cell-type specificity increases, the logistic regression generally has a higher performance gain over the simple average signal over all cell conditions (**Supplementary Fig.3**D), consistent with the report in maxATAC [7].

## 3 Discussion

In this work, we incorporate single-cell transcriptome data into a sequence model and extract gradient-based metrics to predict TF binding in each cell, each peak, and across hundreds of TFs. At the cell-level assessment, our predicted TF activity correlates reasonably with its expression. At the peak-level assessment, using motif scanning, correlation, seqMAE predicted accessibility, and other model-derived metrics, the performance improves over the state-of-the-art multiomics GRN method, LINGER.

Although correlation is often used to validate cell-level variation of TF activity, the relation between TF expression and binding is not always synchronized. We observed varying levels of correlation between TF activity and expression (Fig. 3B). However, due to the limited ground truth ChIP-seq samples across cell types, we cannot determine if the low correlation in some TFs stems from inaccurate estimation or reflects more complex mechanisms.

As we focus on TF binding prediction in this work, only TF expression is used in the model. The architecture can also be easily extended to accommodate transcriptome data of more genes and increase the autoencoder layers if needed, allowing more sophisticated cell representations. However, the scATAC reconstruction performance is mainly limited by the CNN, not the scRNA input. We use one linear layer for the encoder and decoder, as increasing the MLP layers does not improve test set performance. The near-linear relation between accessibility and TF expression makes gradTF nearly constant across cells if the peak is fixed. Hence, the usage of gradTF is limited to peak-level prediction or averaged across a peak set.

## 4 Methods and Materials

### 4.1 scATAC and scRNA data preprocessing

The binarized count matrix of scATAC-seq is processed as in scBasset. Peaks and genes expressed in less than 0.5% of cells are filtered out. All TFs matching entries in the JASPAR database [27] are extracted, and the TF count matrix is extracted first and preprocessed with scanpy [28] using

~~~
scanpy.pp.normalized_total
scanpy.pp.log1p
scanpy.pp.scale
~~~

To obtain DA peaks in each cell type, the PBMC dataset is processed with Signac [29]. The ATAC modality is normalized with TF-IDF, followed by

~~~
FindAllMarkers(object, test.use=‘wilcox’, min.pct=0.1)
~~~

### 4.2 Model architecture

Let 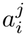 denote the binarized accessibility of peak *i* in cell *j*, with 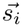 as its one-hot encoded sequence. Let 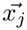 denote the TF expression in cell *j*.

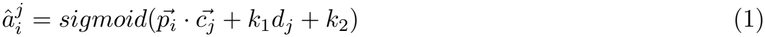

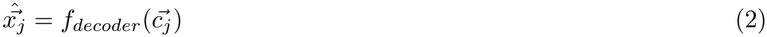

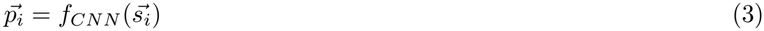

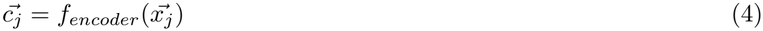

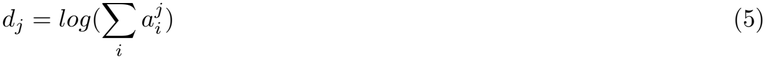

where *k*_1_ and *k*_2_ are the model parameters, respectively accounting for sequencing depth *d*_*j*_ for each cell *j* and overall accessibility rate. The encoder and decoder for TF expression are 1-layer MLPs with batch normalization and no activation. That is, 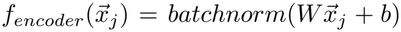. More MLP layers do not significantly improve ATAC prediction in testing sets (In 2-layer MLP, AUROC across cells = 0.675; AUROC across peaks = 0.827). The decoder 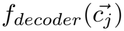 uses a reverse architecture to the encoder. The 1D-CNN uses the same architecture as scBasset. It takes 1,344-bp (one-hot encoded DNAs) and reduces to the final 32 dimensions after 7 convolution blocks and 1 dense block. Each convolution block is made up of a 1D convolution, batch normalization, and max pooling. The dense block maps the output of convolution to 32 dimensions.

### 4.3 Training

The model minimizes the binary cross-entropy loss (BCE) for the ATAC modality and the mean squared error (MSE) for the RNA modality.

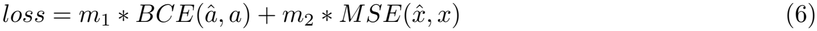

The peak and cell samples are randomly split into training, validation, and testing sets.

For model stability, we first pretrain the CNN parameters for 500 epochs by only using the scATAC modality (similar to scBasset). Each cell vector is the model’s parameter, 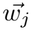.

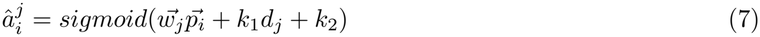

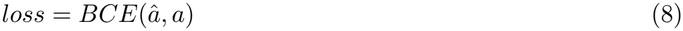

We then fix *k*_1_, *k*_2_, and the CNN parameters, and replace 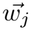 by 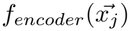 with training the MLP parameters for 20 epochs. Finally, all parameters are trained for 10 more epochs.

### 4.4 Gradient-based metrics

Once the model is trained, we can derive gradient-based metrics with regard to each TF’s motif or RNA level to further decipher TF activity. To remove the effect of sequencing depth, we replace *d*_*j*_ with the mean 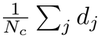, where *N*_*c*_ is the number of cells, and compute the gradients of 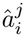 with respect to the two inputs.

Fixing 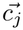, we can obtain the gradient (vector) over a sequence, as follows.

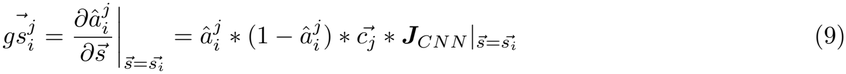

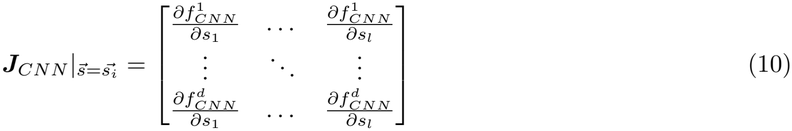

Then, this gradient vector of the input sequence is matched to database motifs with a convolution process, and the highest absolute activation is extracted as the motif matching score, gradSeq. Specifically, let *M*_*k*_ and 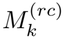 be the position weight matrix of the k-th TF and its reverse complement.

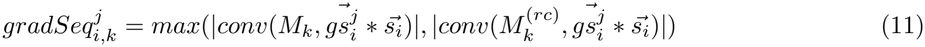

Fixing 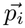, we can obtain the gradient vector of the input TF’s RNA vector, as follows,

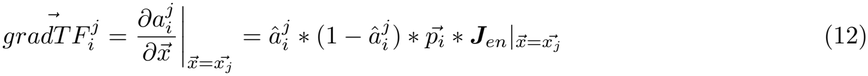

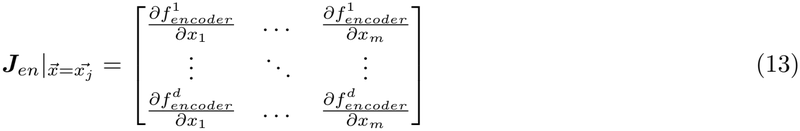

For the k-th TF, we extract the k-th entry, *gradT* 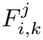 .

### 4.5 Estimating TF activity across cells with normalized gradient product

TF activity is calculated as the product of gradSeq, gradTF, and the normalized predicted accessibility *a*_*norm*_. The normalized accessibility is obtained by 1) replacing the scATAC sequencing depth input to its mean to obtain *â*_0_; 2) *â*_0_ is normalized across peaks, so that all peaks’ accessibility sums to a constant; 3) as the accessibility is used to multiply the gradients that are (peak, cell, TF)-dimensional tensors, the result in step 2) is normalized across TF-cell combinations for comparability.

### 4.6 Predicting cell type-specific TF binding across peaks

Cell type-specific SpearmanR is computed between normalized TF expression and the probability of peak accessibility inferred with PeakVI using default parameters. The motif matching score is the log(p-value) from FIMO. In the absence of a motif, the p-value is set to 1.

Ground truth ChIP-seq data for the PBMC dataset is the same as that used in LINGER from Cistrome DB [30]. ChIP-seqs for the HSPC dataset come from [24]. ChIP data that are not specific to the single-cell datasets’ cell types are compiled from ENCODE as pan-cell, “biased” ground truths. An ATAC peak is labeled positive if it overlaps with any ChIP-seq peak, and negative otherwise.

We take the mean *gradTF* and *gs* for each cell type *C*. As *gs* is a very large matrix that is (peak, |*C*|, sequence_length, 4) dimensional, we approximate it by inputting the mean expression profile for the target cell type. Thus, *gs* for a cell type is computationally the same as for 1 cell.

For each TF, we fit a logistic regression on 10% ground truth peaks or all pan-cell ChIP-seq peaks with different metrics. That is,

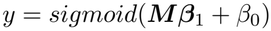

***M*** denotes the combination of metrics. In seqMAE-standard, ***M*** is (log(FIMO p-value), SpearmanR, gradSeq, gradTF, predicted accessibility). In the seqMAE-extended, sequence vectors, 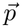, are added. That is, the logistic regression takes d+5 inputs, where d (d=32) is the dimension of 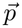.

### 4.7 Benchmark

We run LINGER with the default parameters following its tutorial. Cell-type-specific TF binding scores are obtained from

~~~
LL_net.cell_type_specific_TF_RE_binding
~~~

We run scBasset via the scvi-tools[31] API

~~~
scvi.external.SCBASSET
~~~

following its tutorial. As scBasset only provides cell-level TF activity estimation, it isn’t used to benchmark TF binding across peaks.

### 4.8 Single cell datasets

All single-cell datasets come from the 10x Genomics multiome platform. The human PBMC dataset: https://www.10xgenomics.com/datasets/pbmc-from-a-healthy-donor-granulocytes-removed-through-cell-sorting-10-k-1-standard-2-0-0 Embryonic mouse brain dataset: https://www.10xgenomics.com/datasets/fresh-embryonic-e-18-mouse-brain-5-k-1-standard-1-0-0 The human HSPC dataset (GSE209878) comes from multivelo [23]. Cell type annotations for the embryonic mouse brain dataset and human HSPC datasets are from multivelo.

## 5 Code and data availability

Codes and tutorials are available on https://github.com/Cai-fx/seqMAE. Data used in tutorials are available on https://zenodo.org/records/16810645. Single-cell datasets are available from their respective sources, as mentioned above.

## 6 Acknowledgments

We thank F.C.’s supervisory committee, Prof. Jason Wong and Dai Wei, for insightful discussions, Prof. John Pimanda for kind data sharing, and Statbiomed lab members, especially Shumin Li, Ruiyan Hou, and Mingze Gao, for their continuous close support. This project is supported by the Research Grants Council of the Hong Kong SAR, China (grant number 17126725) and the National Natural Science Foundation of China (grant number 62222217). F.C. is supported by the Hong Kong PhD Fellowship Scheme from the Research Grants Council of Hong Kong.

