## Supplemental Figures S1-S3 for "seqMAE: a sequence-based multiomics autoencoder reveals cellular transcription factor binding landscapes"

### Supplementary Figures

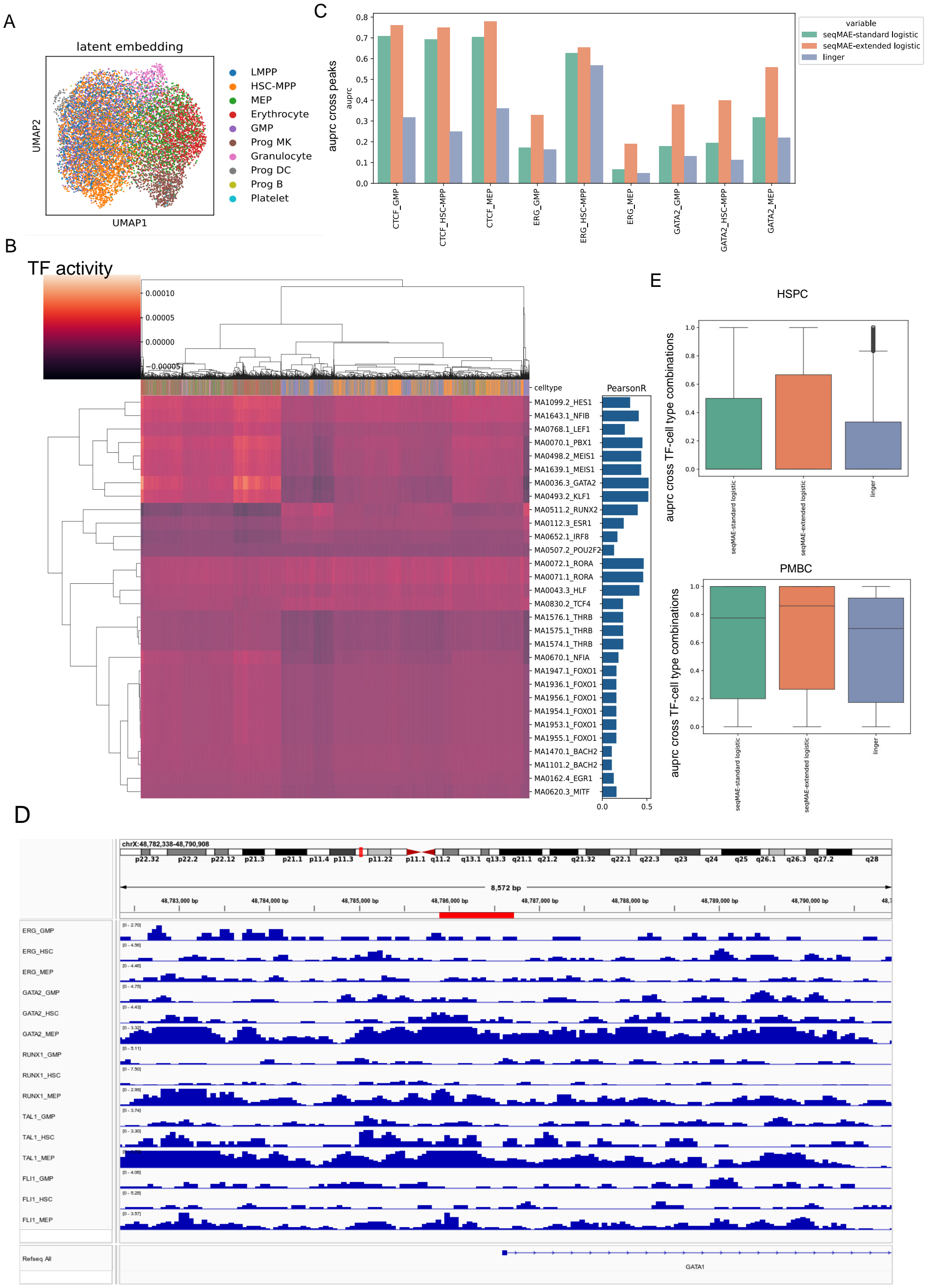


**Figure** S1: TF activity of the HSPC dataset **(A)** Umap of 32-dimensional cell factors. **(B)** TF activity as gradTF*gradSeq*normalized predicted accessibility of the top 20 highest variable TFs that are expressed in >10% cells and their correlation to expression. **(C)** SeqMAE-standard and seqMAE-extended logistic regressions evaluated across peaks. Regressions are fitted on 10% of ground truth peaks. **(D)** ChIP-seq peaks of ERG, GATA2, RUNX1, TAL1 and FLI at GATA1 promoter regions. Red region marks the scATAC peak chrX:48,785,883-48,786,713. ChIP-seq experiments are from [1]. **(E)** SeqMAE-standard and seqMAE-extended logistic regressions evaluated across TF-cell type combinations.

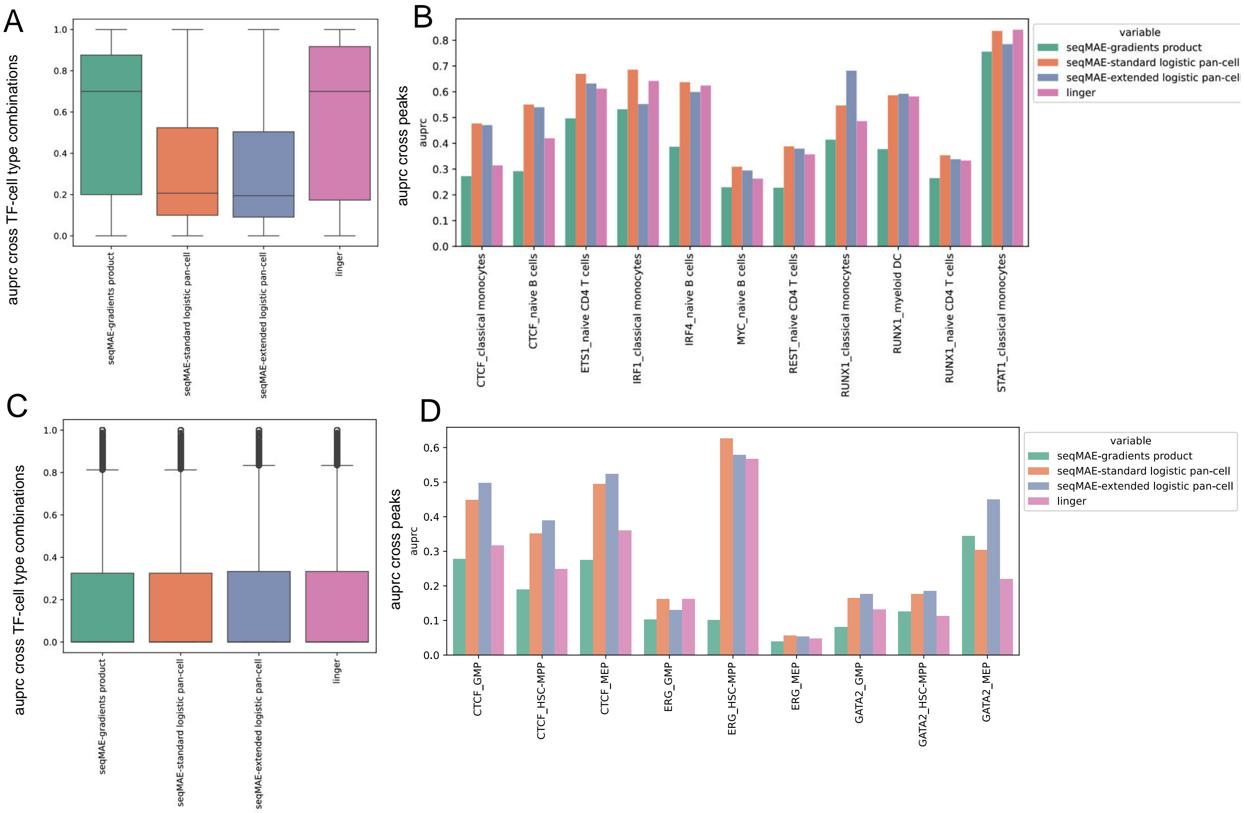



**Figure** S2: Evaluating TF binding prediction when seqMAE logistic regressions are fitted on pan-cell ChIP-seq reference. **(A)** AUPRC aross TF-cell type combinations for the PBMC dataset. **(B)** AUPRC across peaks for the PBMC dataset. **(C)** AUPRC aross TF-cell type combinations for the HSPC dataset. **(D)** AUPRC across peaks for the HSPC dataset.

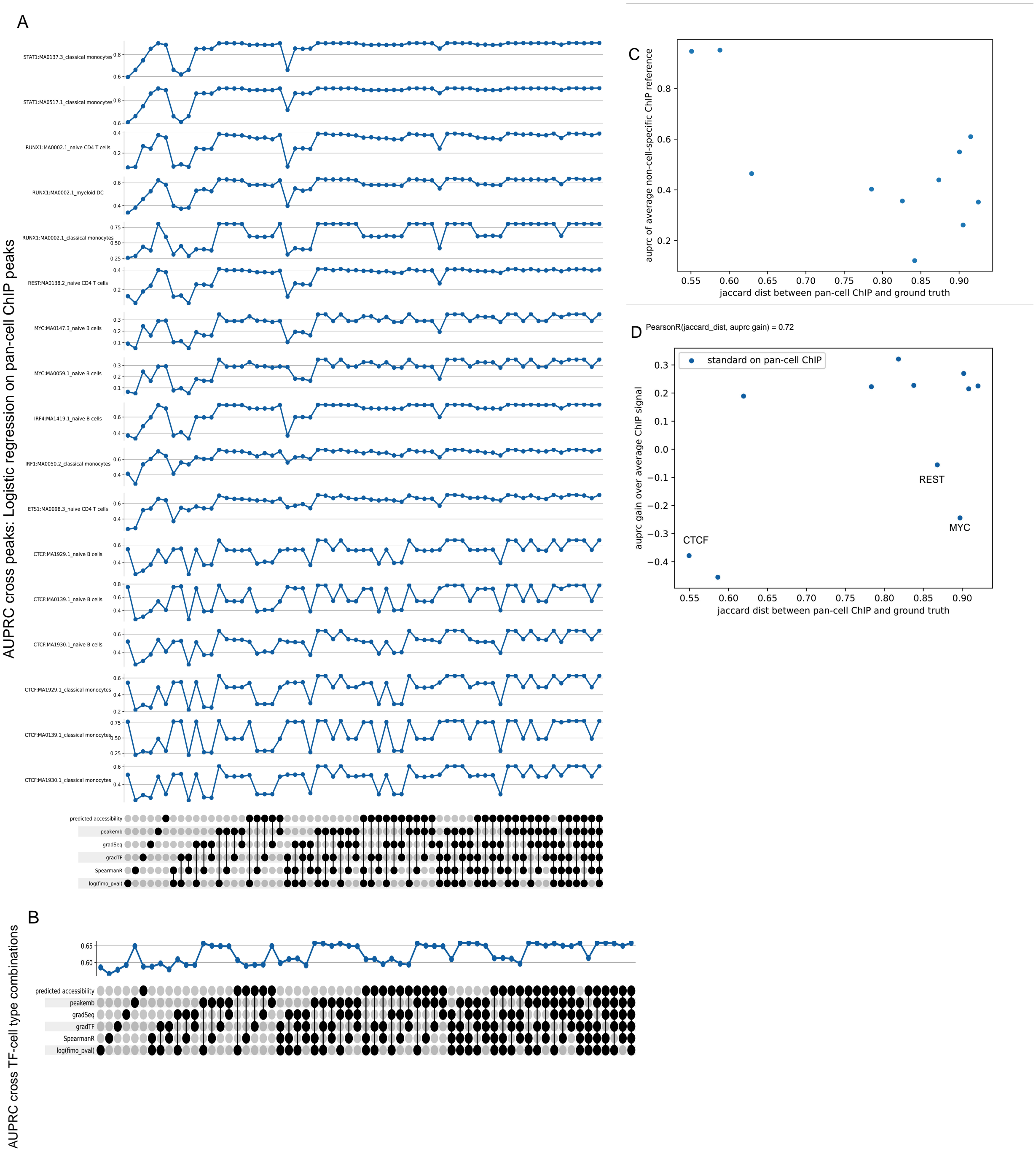



**Figure** S3: Characterizing the individual effect of each metric and pan-cell ChIP signal. **(A)-(B)** Ablation study for TF binding prediction with all combinations of the 6 metrics. ”peakemb”: d-dimensional peak vectors. **(C)** AUPRC of cell type-specific TF binding estimated with ChIP signals averaged over reference cell types. **(D)** AUPRC gain of seqMAE-standard over the averaged signal.
